# Gene-overlap with RelE toxin limits horizontal gene transfer in microbial soil derived communities

**DOI:** 10.64898/2026.12.28.775916

**Authors:** Jennifer L. Chlebek, Jeffrey A. Kimbrel, Sean P. Leonard, Cody S. Madsen, Mimi C. Yung, Yongqin Jiao, Dan M. Park

## Abstract

A barrier to deploying genetically engineered microbes in environmental settings is the risk that horizontal gene transfer (HGT) will spread engineered traits to native microbes. Although several HGT prevention methods have been developed, they have rarely been tested beyond model host organisms. Here, we evaluated a gene-overlap strategy—in which a toxin gene (*relE*) is encoded in an alternative reading frame within a gene of interest (GOI, *ilvA*)—for its ability to prevent GOI transfer in bacterial populations ranging in complexity from single isolates to soil-derived communities. The design effectively limited gene transfer in diverse Gram-negative and Gram-positive soil isolates and within a synthetic soil consortium. Fluorescence-activated cell sorting revealed a ∼1,000-fold reduction in transformation in a soil-derived microbial community. Of the 13 species that dominated the soil-derived community, only three acquired the *ilvA^WT^* vector and one acquired the *ilvA/relE* overlap, indicating that the *relE* toxin further restricts recipient host-range. Using a large-scale selection approach, we also assessed whether native RelB antitoxins could neutralize RelE. Naturally occurring RelB from *Escherichia coli* and sequence-similar homologs neutralized RelE, but only 0.8% of RelB homologs from soil metagenomes were functional, suggesting that natural immunity to this overlap design may be minimal in soil environments. Finally, computational analysis showed that *relE* can be feasibly encoded within many additional GOIs, underscoring its broader potential for preventing HGT. Together, these results demonstrate the feasibility for toxin-based gene overlap as an effective, generalizable strategy for mitigating HGT of engineered DNA in soil microbial communities.

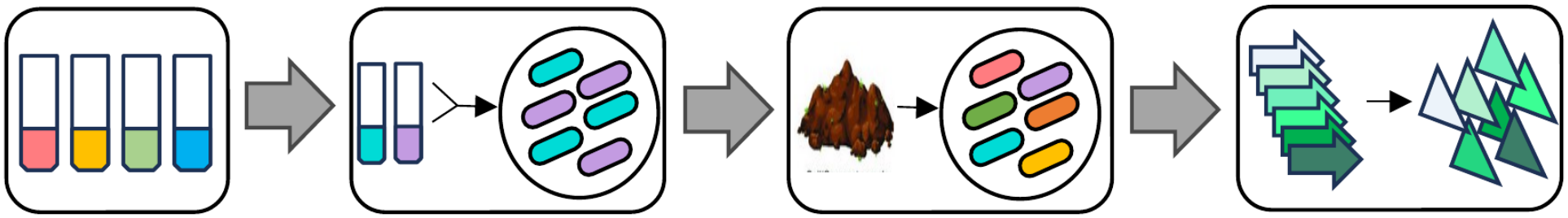

## INTRODUCTION

Genetically engineered microorganisms (GEMs) are poised to advance a diverse range of environmental applications, including bioremediation ^1–3^, biosensing ^4–6^, biomining ^7–10^, and biofertilizers^11–14^. In many envisioned applications, microbes would be released into the open environment on a large scale, where they would exist in proximity to native soil communities, raising the potential for horizontal transfer of genetically engineered DNA^15,16^. Horizontal gene transfer (HGT) is pervasive in the environment and a fundamental part of bacterial evolution ^17–20^, enabling the dissemination of genes across different genera, phyla and even kingdoms ^21–24^. A particular concern for GEMs is the potential for HGT to spread traits that confer a growth defect or advantage, such as the ability to use minerals or xenobiotics more efficiently as growth nutrients^25^. Thus, HGT of engineered genes could cause imbalance in the native microbiota and lead to unforeseen environmental consequences. Therefore, incorporating built-in biocontainment strategies that insulate engineered DNA from native microbiota is an important consideration when developing GEM technologies for environmental applications^26–30^.

Several strategies have been developed to limit the horizontal transfer of recombinant DNA. A CRISPR-mediated approach was implemented as a kill-switch to degrade specific engineered DNA regions, demonstrating effective cell killing and a reduction in target DNA^31^. HGT can also be mitigated by genomic recoding to confer an alternative genetic code or enable the use of non-canonical amino acids in a gene of interest (GOI), which obstructs translation of horizontally transferred DNA^32–35^. However, the portability of this approach to organisms beyond *Escherichia coli* is currently limited by the need for extensive genome recoding. Other methods to mitigate plasmid spread^36^ include deletion of genes required for conjugation^37^, use of conditional origins of replication paired with host-encoded replication initiation factors^38^, or use of plasmid-encoded toxins in conjunction with host-encoded immunity^39^. Although these methods are more generalizable, they encode genetic devices at loci physically separated from the GOI, which may not prevent HGT mechanisms such as natural transformation and transduction that transfer small DNA fragments^40^.

One approach that extends the concept of HGT-triggered lethality is synthetic gene entanglement, where a GOI and a toxin are encoded within the same DNA sequence space through overlapping alternative reading frames^41^. By directly linking the toxin to the GOI, this gene overlap approach can more effectively prevent HGT compared to approaches in which the two genes are physically separated, as mutations that inactivate the toxin are more likely to concomitantly inactivate the GOI^41,42^. Other notable advantages include suitability for both plasmid and chromosomal configurations and generalizability to non-model hosts^43^. In an initial proof-of-concept, encoding a bacterial toxin (*ccdB*) within a mock GOI (*ilvA,* encoding threonine deaminase) precluded plasmid transformation into *E. coli* cells except for a fraction of cases where both *ccdB* and *ilvA* were inactivated^41^. Subsequent studies have extended this concept to other toxins and bacterial hosts, demonstrating that gene overlap approaches employing *hicA* and *tse2* can reduce transformation with the tetracycline resistance gene (*tetA*) by10^3^-10^6^-fold in a subset of bacterial isolates beyond *E. coli*^42,44^.

While many HGT prevention methods have been effective in model systems—primarily *E. coli* and single isolate species—few have been tested in more environmentally relevant scenarios, such as with native bacterial communities^20,29,45^. This knowledge gap limits our ability to evaluate the environmental translatability of these systems^46^ and understand the vulnerabilities of their designs^47–49^. For example, one study showed that when an *E. coli* strain with a recoded genome was exposed to wastewater samples, bacteriophages could thwart the HGT mitigation strategy by carrying their own compensatory tRNA genes, which restored translation of the codons deleted in the host^33^. Furthermore, a multi-layered biocontainment system with an entangled toxin was shown to have a lower mutational escape rate in monoculture compared to the gastrointestinal tract of a mouse-model system^50^. These observations underscore the need for a more systematic assessment of the efficacy and failure mechanisms of HGT restriction systems across diverse communities and non-model microbial contexts.

Herein, we evaluated the capacity of an overlapping toxin to suppress gene transfer in diverse microbial species from soil environments. Specifically, we tested whether a previously optimized gene overlap pair^43^ *ilvA*/*relE*^RBS3^ (hereafter referred to as “*ilvA/relE*\*”)—composed of *relE,* encoding a mRNA-degrading endoribonuclease of the type II toxin-antitoxin (TA) family^51^ and *ilvA*, encoding threonine deaminase—could prevent the transfer of *ilvA* in soil microbes using a series of transformation and conjugation experiments ranging from single isolates to a soil-derived community. In this overlap, *relE* from *E. coli* (recoded to maintain wild-type (WT) amino acid sequence) is embedded in the +1 frame of the C-terminal regulatory domain of *ilvA.* Significant missense mutations (79% amino acid changes) were introduced within this overlap region of *ilvA* to accommodate the WT RelE amino acid sequence (**Fig. 1A**) ^41^. In prior work, we optimized the internal RBS for enhanced *relE* toxicity while maintaining robust threonine deaminase activity and showed that selecting for *ilvA* function increased the mutational robustness of a kill-switch circuit employing the *ilvA/relE\** overlap design^43^. In this study, we show that overlapping *relE* can provide an effective means to prevent the transfer of *ilvA* in a range of soil microbes and that the vast majority of native *relB* anti-toxins sampled from soil microbes do not neutralize *relE* toxicity. Our work not only demonstrates the proof-of-concept that overlapping *relE* toxin can be an effective tool for biocontainment but also highlights considerations for using HGT prevention strategies to study ecological interactions.

**Fig 1.**
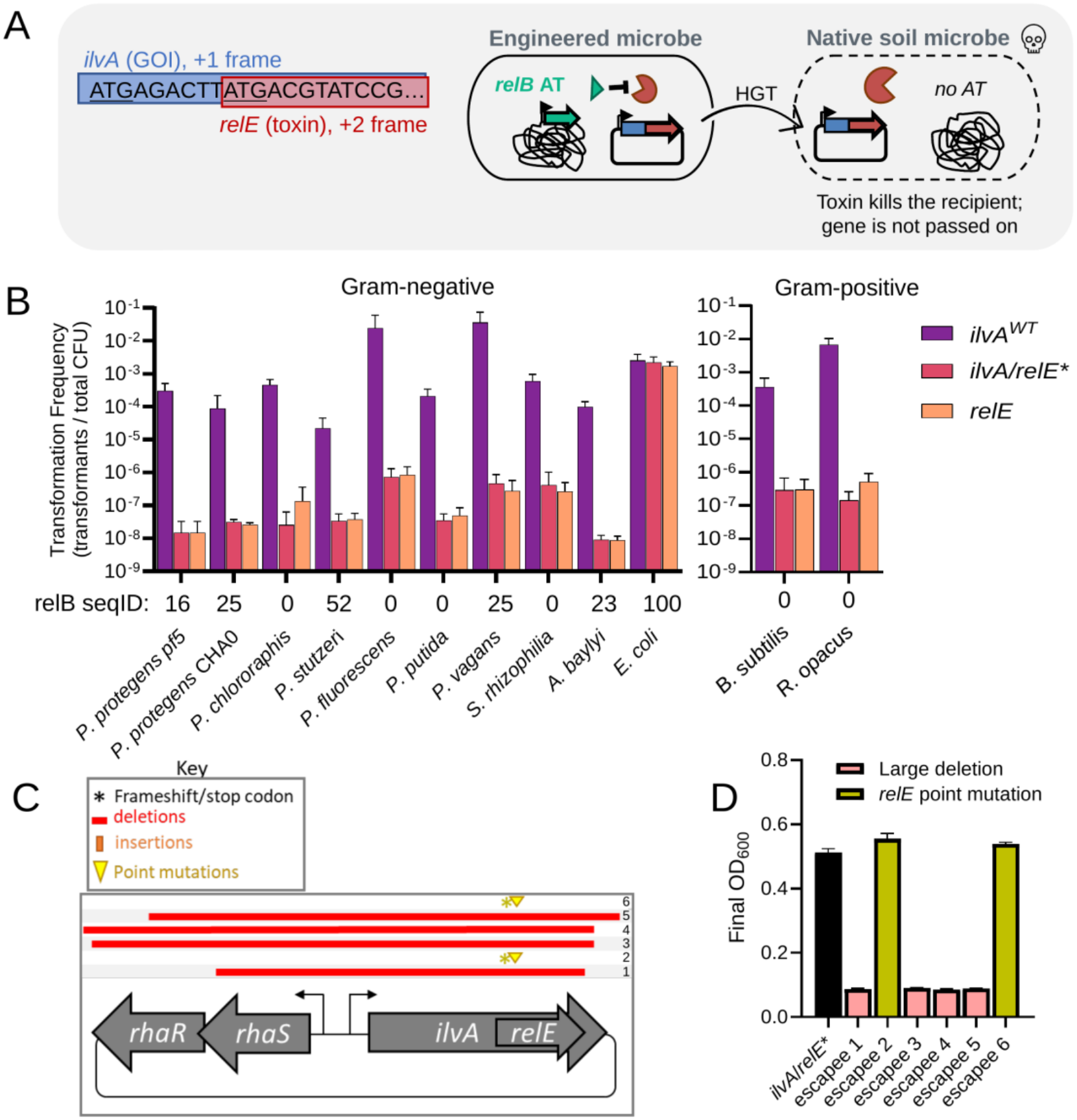
Gene overlap with *relE* toxin prevents horizontal transfer of a gene of interest in individual soil isolates. **(A)** Diagram of gene overlap configuration and strategy for mitigating horizontal gene transfer. **(B)** To assess RelE toxicity, vectors harboring P*_rhaBAD_*-*ilvA^WT^, relE, or ilvA/relE\** were transformed via electroporation or natural transformation into the species listed, and the frequency was reported as transformants/total colony forming units (cfu). *P. protegens* pf-5, *P. fluorescens* SBW25, *P. stutzeri* JM300, *P. chlororaphis* 30-84, *P. protegens* CHAO, *P. putida,* and *E.coli* were transformed with the Pseudomonas specific vector P_JUMP-T24_. *Acinetobacter baylyi*, *Stenotrophomonas rhizophila,* and *Pantoea vagans* were transformed with the broad-host range vector RSF1010. *B. subtilis* and *R. opacus* were transformed with pDR111 and pDD56 plasmids, respectively. For the RelB genes identified in each species, the percent sequence identity compared to *E. coli* RelB is listed next to each name. See *Methods and Materials* for more details. **(C)** Schematic showing the types of mutations seen after sequencing *P. chlororaphis* toxin-escape transformants from the +*ilvA*/*relE\** condition. **(D)** Growth of a Δ*ilvA*Δ*tdcB* P*_cymR_*-*relB P. protegens* strain harboring the escape vectors shows most of breakthrough mutations results in reduced growth (non-functional *ilvA*) in minimal media. Growth is reported as OD_600_ after 15 h. All data are shown as the mean ± standard deviation (SD) and are from at least three independent replicates.

## RESULTS

### An overlapping toxin limits GOI transfer in individual soil microbes

As an initial test of HGT, we evaluated whether overlapping *relE* could prevent the transfer of *ilvA* into a panel of 11 individual soil isolates composed of both Gram-negative and Gram-positive bacteria. The *ilvA/relE\** overlap design and non-overlapping controls (i.e., *ilvA*^WT^ and *relE^Ec^*, WT *relE* from *E. coli*) were placed under the control of a rhamnose-inducible promoter on either a vector bearing a *Pseudomonas*-specific origin of replication (pJUMP24 ^52^) for transformation tests with six Pseudomonas isolates or the broad-host range vector RSF1010 ^53–55^ for tests with *Acinetobacter baylyi*, *Stenotrophomonas rhizophila,* and *Pantoea vagans.* Transformation tests with *Rhodococcus opacus PD630* employed an arabinose inducible system on a vector containing an origin that replicates in *Actinobacteria* (pDD56^56^). To assess natural transformation of *Bacillus subtilis,* we quantified chromosomal integration of *ilvA/relE\** and controls using an arabinose-inducible promoter on a pDR111 integration vector^57^.

The transformation frequency was first assayed in naïve (*relB*-) and immune (*relB*+, chromosomally integrated P*_cymR_*-*relB^Ec^*) *Pseudomonas protegens* Pf-5 strains using electroporation. In the *relB+* immune strain, all vectors transform at similar frequencies when supplemented with cumate inducer, whereas only *ilvA^WT^* transfers into the naïve *relB-* strain (**Fig. S1**). Next, we tested transformation of the vectors into the other 10 naïve soil isolates and observed similar results to the *P. protegens relB*- naïve strain; *ilvA*^WT^ was transformed with efficiencies ranging from 10^-4^ to 10^-1^ transformants/total CFU, whereas transformation frequency (or the frequency of chromosomal integration in the case of *B. subtilis*) was reduced for plasmids harboring the toxin *relE* or *ilvA*/*relE\** by 2 to 5 orders of magnitude (**Fig. 1B**). The addition of inducer (either rhamnose or arabinose) was not required to mitigate transfer of *ilvA*/*relE\** or *relE* plasmids, indicating that RelE is highly potent as a toxin in each of these strains. Conversely, *ilvA*/*relE\** could be readily transformed into *E. coli*, which contains a natural chromosomal copy of *relB* encoding the RelB^Ec^ anti-toxin (**Fig. 1B**). Consistent with the observed RelE toxicity in the soil microbes, a bioinformatic survey of the 11 isolate genomes revealed RelB anti-toxins with only 16-52% amino acid sequence identity to RelB^Ec^ or a lack of *relB* altogether (**Fig. 1B**).

Interestingly, almost no transformants were observed for vectors harboring *ilvA*/*relE\** (within our experimental limit of detection). The few transformant colonies detected from *P. vagans* and *S. rhizophila* did not facilitate growth when propagated in liquid medium, suggesting that they maintained a functional *relE* toxin^44^. Six *P. chlororaphis* colony recipients were obtained that maintain growth when propagated. Sequencing the vectors from these transformants revealed large truncations across the entire P*_rhaBAD_*-*ilvA*/*relE\** circuit (4/6 colonies) or nonsense mutations in *relE* (2/6 colonies), which likely ablate *relE* activity (**Fig. 1C**). To test whether *ilvA* function was retained in each of these mutants, we transformed the vectors into an immune *relB*+ *P. protegens* strain that was also auxotrophic for isoleucine (Δ*ilvA*Δ*tdcB*^43^) and quantified growth in minimal medium. Strains harboring plasmids with large truncations in *ilvA/relE\** remained auxotrophic for isoleucine, whereas vectors harboring nonsense mutations in *relE* maintained *ilvA* function and supported growth in minimal medium (**Fig. 1D**). Collectively, these data confirm that RelE is toxic in a diverse range of bacteria, in agreement with reports showing that its function extends across kingdoms (to *Saccharomyces*)^58^, and also reveals a range of escape mutations that inactivate the toxin and can either inactivate IlvA or maintain IlvA function.

### Toxin-encoded gene overlap limits transfer of a gene of interest in microbial soil communities

Next, we focused on testing this biocontainment system in more complex soil communities. We started with a previously characterized synthetic community (SynCom) derived from the switchgrass rhizosphere composed of 16 different species members^59^. Through tests of plasmid compatibility (i.e., transformation with RSF1010) and antibiotic susceptibility (i.e., tetracycline sensitivity), we narrowed this list down to five members for HGT testing: *Bosea sp*, *Variovorax sp*, *Burkholderia sp*, *Rhizobium sp*, and *Lysobacter sp*. Transfer rates via conjugation were tested in each individual member and in the mixed SynCom composed of all five isolates. The donor strain was an *E. coli* DAP auxotroph (MFDpir^60^) harboring RSF1010 with *ilvA/relE\** or the nonoverlapping controls (**Fig. 2A**). We observed that vectors harboring *ilvA*/*relE\** and *relE* reduced transformation by multiple orders of magnitude in all individual members as well as in the SynCom compared to vectors harboring only *ilvA^WT^* (∼10^6^-fold reduction for *ilvA/relE\** in the SynCom; **Fig. 2B**).

**Figure 2.**
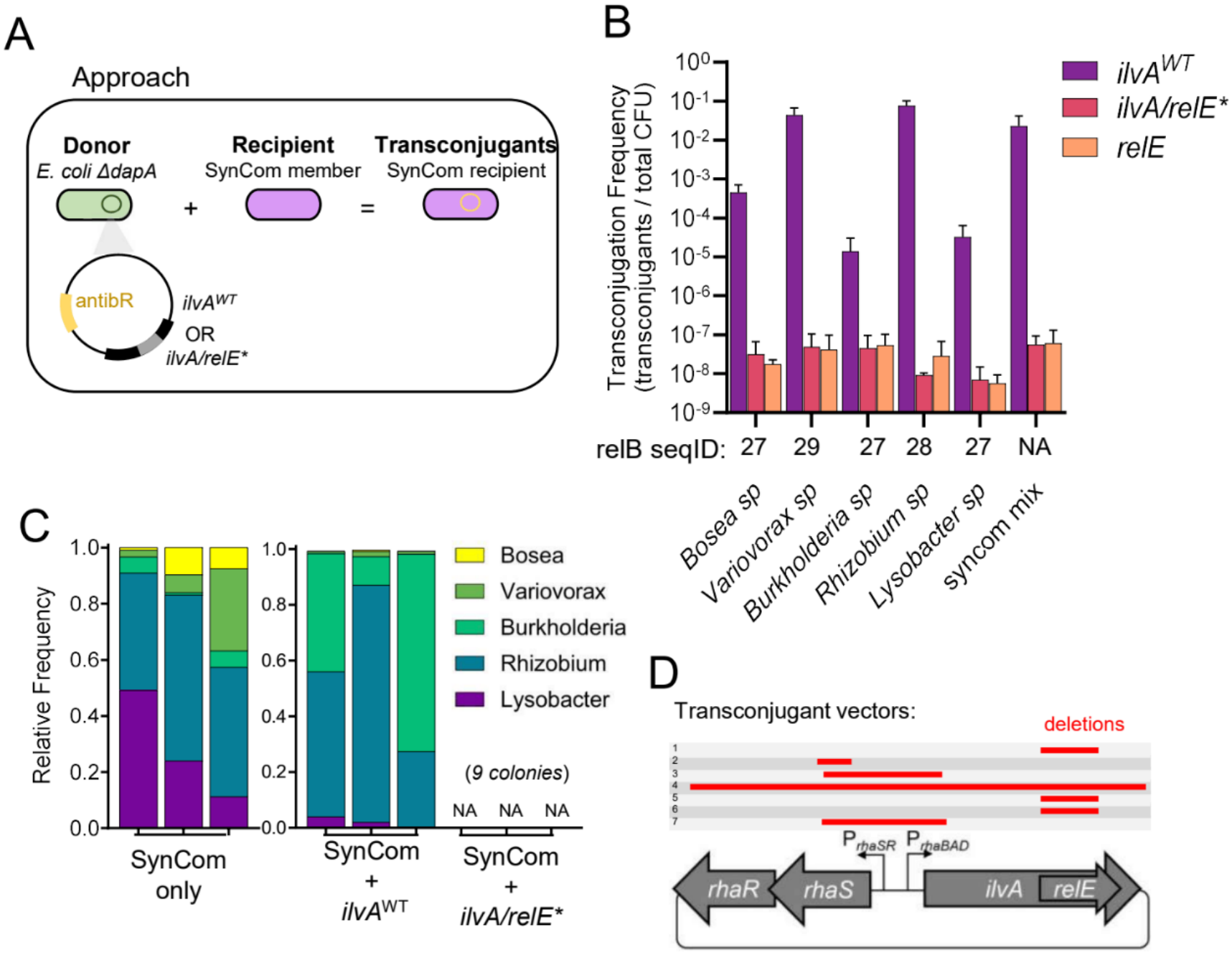
Gene overlap construct *ilvA/relE*\* prevents HGT in a five-member synthetic soil consortium. **(A)** Diagram showing approach overview to measure transfer of GEM vector into synthetic microbial community. **(B)** Vectors harboring RSF1010-P*_rhaBAD_*-*ilvA^WT^, relE* or *ilvA/relE\** were transformed via conjugation with an *E. coli* donor into the species listed and the frequency was reported as transformants/total colony forming units (cfu). For the RelB genes identified in each species, the percent sequence identity compared to *E. coli* RelB is listed next to each name. Data are shown as the mean ± SD from three independent replicates. **(C)** Relative abundance of the five soil species in the output populations from the mixed community transformation determined by 16s sequencing. Frequency was determined by dividing the read counts of each individual species by the total read counts for all species identified in that sample. Each bar represents one independent replicate from each listed condition. **(D)** Schematic showing the types of mutations observed after whole plasmid sequencing the transconjugant colonies from the *ilvA*/*relE\** condition in panel **C**. This reveals the types of mutations that allow for growth in the presence of the *relE* toxin. All vectors were found in *Variovorax* sp. colonies.

Using 16S rRNA gene sequencing, we determined the relative abundance of species in the SynCom before and after transformation with the *ilvA*^WT^ vector. The starting SynCom was composed of a distribution of all five isolates, but the transconjugant SynCom with *ilvA*^WT^ was primarily composed of *Rhizobium* and *Burkholderia* isolates (**Fig. 2C** and **S2**). The high rates of *Rhizobium* transconjugation were expected due to its higher relative abundance and individual transconjugation frequency compared to the other isolates; however, *Burkholderia* was the second most abundant transconjugant species even though the individual transconjugation frequency of this strain was ∼3-logs lower than *Rhizobium*. This indicates that growth rate, abundance and individual transconjugation rates are not necessarily direct indicators of species performance in a community setting. We identified nine *ilvA/relE\** SynCom transconjugant colonies: seven from *Variovorax* and two from *Rhizobium*. Sequencing the plasmids isolated from the *Variovorax* colonies revealed two general mutational outcomes: three vectors contain a deletion localized to *relE* while four contain deletions of the entire promoter region or a large portion of *rhaS* regulator (**Fig. 2D**). We were unable to isolate plasmid DNA from the *Rhizobium* transconjugant colonies. Given that prior data indicates the C-terminal portion of IlvA was not essential for function, these former transconjugants likely represent non-contained, escaped vectors with functional *ilvA* whereas the latter likely contain a non-expressed *ilvA* (**Fig. 1D**)^43^. This indicates that if rare escape transconjugation events occur, many of the resulting transconjugants are likely to carry a non-functional GOI.

As a more environmentally relevant test of HGT mitigation, we extended the conjugation assay to a bacterial community extracted from soil samples collected from a grasslands site in Hopland, CA^61^. To identify transconjugants and distinguish them from the donor, we employed an *E. coli* donor strain with both a chromosomally-integrated, constitutive mCherry expression cassette^62^ and a RSF1010 vector with a constitutively expressed *gfp* and either *ilvA*^WT^ or *ilvA/relE\**. Following conjugation of the soil community with the *E. coli* donor strain, Fluorescence-Activated Cell Sorting (FACS) was used to sort cells based on the presence and/or absence of GFP (green) and mCherry (red) fluorescence (**Fig. S3**)^63,64^. Of the ∼three million microbes sorted per condition, we observed ∼1,000-fold fewer conjugation events (high green, low red fluorescence) when the donor harbored the *ilvA/relE*\* vector compared to *ilvA^WT^* vector (**Fig. 3A-B**). This revealed that, even in a more complex natural community setting, *relE* gene-overlap could significantly prevent the transfer of an engineered vector to soil community members.

**Figure 3.**
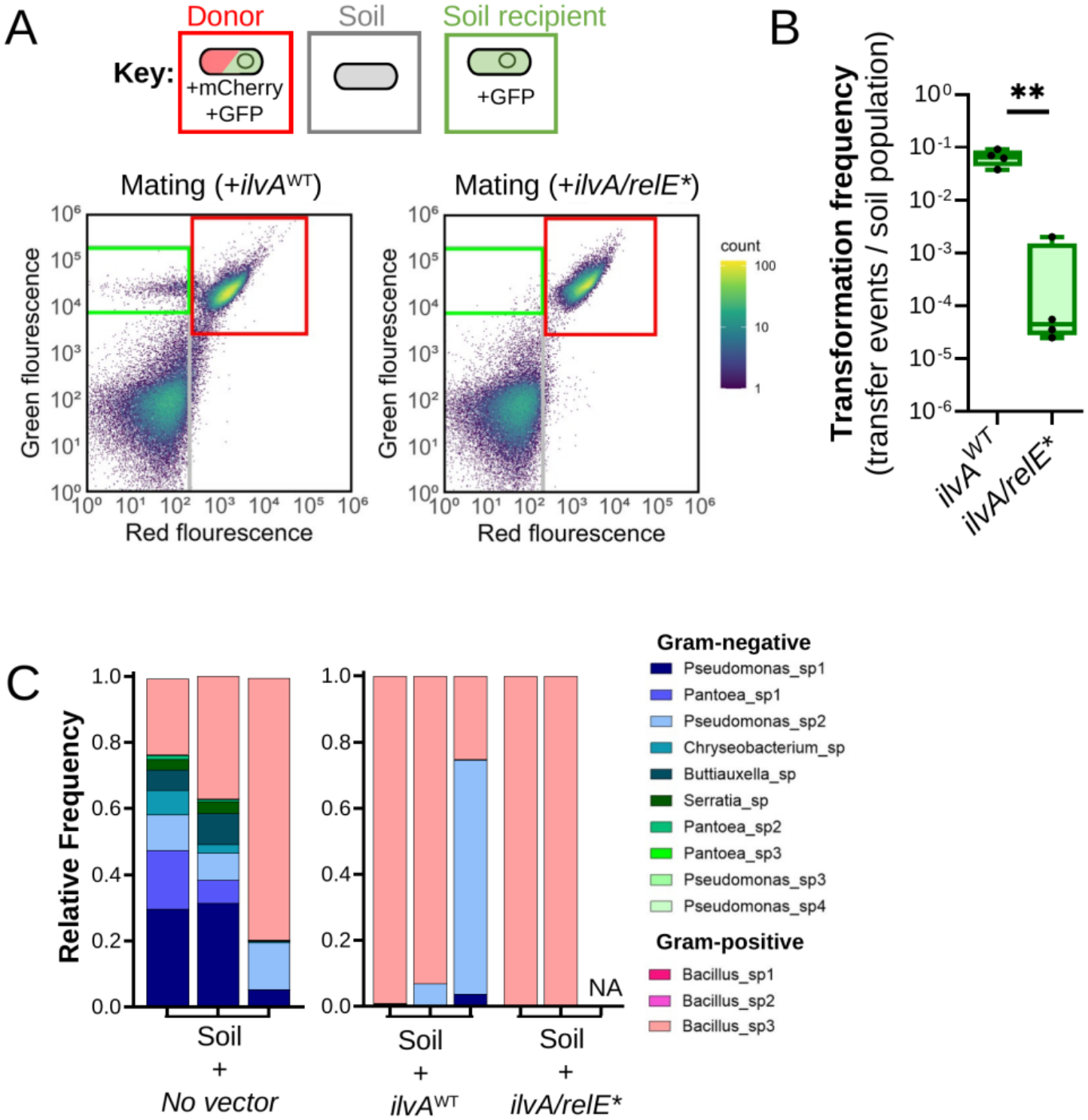
Overlap with *relE* toxin prevents HGT of gene-of-interest (*ilvA*) vector into a microbial soil community. **(A)** FACS was used to assess transconjugation events after donor *E. coli* strains harboring *gfp*-trackable RSF1010 plasmids was mated with a microbial community isolated from Hopland Soil. Graphs show 100k events representative of the 3 million events sorted per condition. Gate drawing was determined based on sorting each control population individually as seen in **Fig. S3**. The red gate shows the *E. coli* MFDpir donor, the grey or “dark” gate shows the soil microbes, and the green gate shows the soil recipients with the GFP plasmid. Data are representative of 3 independent biological replicates. **(B)** Transformation frequency was calculated by dividing the number of soil recipient events (green gate) by the number of soil only (grey gate) events. Student T-test significant difference; ** p < 0.001. **(C)** Relative abundance of taxa in the output populations from the soil community transformation, determined by 16s sequencing. The isolated soil community was incubated with an *E. coli* donor strain either harboring “no vector”, or RSF1010-*gfp* plasmids with “ilvA^WT^” or “*ilvA/relE*”. Relative frequency was determined by dividing the read counts of each individual species by the total read counts for all species identified in that sample. Each bar represents one independent replicate from each listed sample type. Each condition had three replicates, except for the “*ilvA/relE\**” samples which had growth in only 2/3 replicates.

We next sought to characterize the bacterial diversity in the original Hopland soil-extracted community and identify the specific transconjugant strains that received donor plasmid using 16S rRNA gene sequencing. The pre-FACS soil-derived communities exhibited a moderate level of diversity—with 20 distinct genera from 11 different phyla—however, these soil populations were mostly composed of a single *Bacillus* genus (**Fig. S4**). We hypothesized that incubation with a donor strain and flowing through FACS might alter community composition, so we included a control soil population that was incubated with an *E. coli* donor without a plasmid and sorted for the “dark” grey-gated (low green, low red fluorescence) population using FACS. The 16S rRNA gene sequencing showed that this “soil no vector” population contained 13 distinct species from three different phyla and was more evenly distributed than the soil only population (**Fig. 3C** and **Fig. S2** and **S4**). For all samples, an outgrowth step was included after sorting to generate sufficient biomass for sequencing and determine the stability of the plasmid propagation. As such, the relative composition of transconjugants depends on both the relative frequency of transconjugation and the growth rate of the transconjugants. Sequencing further revealed that transconjugation with the plasmid harboring *ilvA^WT^* was only observed in a single *Bacillus* sp. isolate and two *Pseudomonas* sp. isolates. In contrast, a single *Bacillus* sp. isolate dominated the population of *ilvA/relE\** transconjugants and only 2/3^rd^ of the *ilvA/relE*\* matings resulted in enough sorted transconjugant events to sequence (**Fig. 3C**).

To probe the prevalence of functional anti-toxin relB in the soil-derived community, we completed a metagenome assembly on the pre-sorted soil-only population (mostly *Bacillus* and *Pseudomonas* sp.) (**Fig. S4**). We determined that of the organisms present in the extracted soil community, there was a single *relB* homolog found in the genome of a Pseudomonad and no predicted *relB* detected in *Bacillus*. The identified Pseudomonad RelB has 22% amino acid sequence identity with *E. coli* RelB, which is similar to the relative sequence identity of RelB from *Pseudomonas* protegens CHAO that did not exhibit resistance to *E. coli* RelE (25% identical to RelB^Ec^) (**Fig. 1B**). This suggests that the identified Pseudomonad RelB is ineffective in neutralizing RelE toxicity, which is consistent with our findings that RelE was toxic to *Pseudomonas* transformants in the isolated soil community (**Fig. 3C**). Given our prior mutational analyses (**Fig. 1C**, **2D**), we predict that the *Bacillus ilvA*/*relE\** transconjugants in this system either harbored vectors containing genetically inactive *relE* or were naturally fluorescent; however, distinguishing between these cases is difficult as the transconjugants appear to lose the plasmid after a single round of passaging without selective pressure to maintain the vector (**Fig. S5**). These data suggest that with this soil derived consortium and broad host-range vector, even gene transfer that is more fitness-neutral (*i.e. ilvA*) is limited to certain species and that the *relE* toxin gene further restricts recipient host-range diversity.

### Large-scale screen to assess antitoxin activity from diverse bacteria

In addition to escape via mutational inactivation of *relE* (**Fig. 1D** and **2D**), another potential failure mode of using toxin gene-overlap as a HGT mitigation approach could be the innate immunity of neighboring soil microbes to the overlapping toxin, as the type II TA family (including the cognate *relB*) is widely prevalent among bacterial species^65–68^. We therefore sought to determine the *relE* neutralization landscape using a large and diverse panel of naturally occurring *relB* antitoxins with varying degrees of sequence homology to *E. coli* RelB. To understand the prevalence of *relE-relB* TA systems in soil bacteria, we performed a bioinformatic analysis of all bacterial metagenomes in the JGI Genomes Online Database (GOLD)^69^ collected from soil samples. Of the 4,157 genomes identified, ∼46% (1,919 genomes) contained at least one predicted *relE*-*relB* TA system, with the majority of RelBs having less than 40% amino acid identity to WT *E. coli* RelB (**Fig. 4A**). This is consistent with our observation that most of the RelE-sensitive soil isolates tested above have *relB* antitoxins with <50% amino acid sequence identity to RelB^Ec^. To expand the diversity of *relB* genes in the test set, we performed a protein BLAST using the NCBI non-redundant (NR) database and selected an additional 4,012 RelB variants that range from 24-100% amino acid identity to RelB^Ec^ (**Fig. 4A**). From this pool, we down-selected RelB variants between 75-82 amino acids long (to enable oligo library assembly) and tested 1,427 unique variants from the BLAST pool and 506 variants from the soil microbes identified in the JGI GOLD database. We also included control sequences that were known to be either functional (*E. coli relB^WT^*) or non-functional (*P. stutzeri relB*) for antitoxin activity. This down-selected panel of 1,943 *relB* variants was derived from a diverse phylogenetic range of microbes including representatives from 18 distinct phyla encompassing 163 distinct genera (**Fig. 4B** and **S6**).

**Figure 4.**
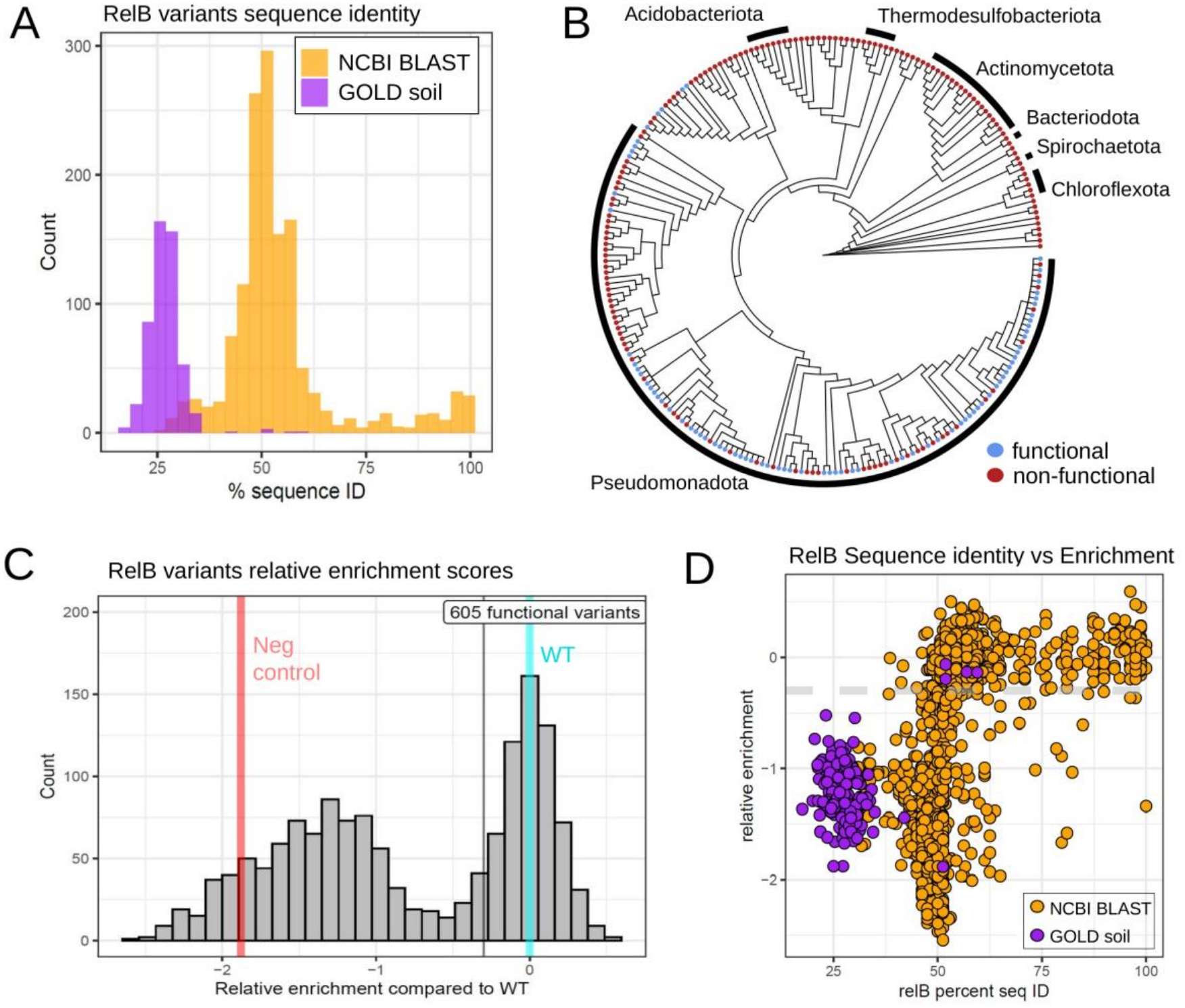
Large-scale *in vitro* assessment of RelB antitoxin activity in diverse bacteria. **(A)** Histogram showing the distribution of RelB antitoxin sequence identities from the library of *relB* sequences found in the soil microbes identified in the GOLD Bio Database (purple) or from a more comprehensive NCBI BLAST search (orange). Percent sequence identities were determined against WT *E. coli* RelB sequence**. (B)** Phylogenetic tree of organisms harboring *relB* sequences found in the GOLD and NCBI databases. Representative phyla are annotated and a colored dot at the end of a branch indicates functionality determined in the enrichment assay (blue is functional, red is non-functional). Phyla were not indicated if nodes were non-monophyletic or included <10 species. More details are found in *Methods and Materials*. **(C)** Histogram showing the relative enrichment to WT *relB^Ec^* (vertical cyan line) of a library of *relB* variant sequences after screening against a RelE toxin. *relB* sequences with relative enrichment scores >-0.3 (vertical black line) were considered functional. The negative control vector harbored *P. stutzeri relB* (vertical red line). All data are the median of three independent replicates. **(D)** Relationship between the amino acid sequence identity and the relative enrichment of the *relB* antitoxin library. Each dot represents one RelB sequence from either the GOLD Bio Database (purple) or the NCBI BLAST search (orange). The grey dotted line represents the functionality cut off for RelB. n = 1,445 variants.

To evaluate whether native *relB* genes could neutralize the toxic effects of RelE^Ec^, we conducted a pooled selection in a *P. protegens* host containing a chromosomally integrated copy of tightly inducible P*_BAD_*_-riboswitch_-*relE*. The panel of 1,943 *relB* genes was cloned into pJUMP-T24 plasmid under the control of a rhamnose-inducible promoter and transformed into the *P. protegens* P*_BAD_*_-riboswitch_-*relE* strain (**Fig. S7**). The functionality of each *relB* was determined by quantifying abundance after 12 hours of *relE* induction relative to the uninduced condition. A bimodal distribution of relative enrichment values was observed among the *relB* genes, revealing a distinct separation between functional and non-functional variants (**Fig. 4C**). As expected, *relE*-induced toxicity was suppressed by *E. coli relB*^WT^ expression but not by the negative control vector harboring *gfp*, confirming the efficacy of the assay (**Fig. 4C** and **S7**). Of all the *relB* sequences tested, ∼41% were functional and neutralized *E. coli relE* (**Fig. 4C**).

Plotting the relative enrichment of *relB* variants against their sequence identity showed that most functional variants have >50% sequence identity to RelB^WT^ and that RelB functionality positively correlated with percent sequence identity (**Fig. 4D**). Recent work suggests that antitoxin activity is highly toxin specific^70–72^ and that in some systems, >60% sequence identity is required for antitoxins to act on homologous toxin systems^73^ which is consistent with the majority of our tested *relB* sequences being inactive against the *E. coli relE* toxin (**Fig. 4D**). To ascertain what distinguishes functional from non-functional RelBs of similar overall identity, we compared residue conservation at the RelB–RelE binding interface across identity bins^74–76^ (**Fig. S8A-D**). Functional variants with >40% identity retained the interface residues, whereas non-functional variants in the same identity range showed less conservation at these positions (**Fig. S8B**). For the single functional low-identity (<40%) variant, the chemical properties of interface residues were more preserved even when the amino acids themselves differed (**Fig. S8C**). Thus, our data suggests that both sequence identity and conservation of key interface residues are indicative of antitoxin functionality.

Interestingly, the majority of the functional RelBs were from the NCBI BLAST database and less than 0.8% of the GOLD soil bacterial-derived *relB* genes neutralized *relE* (**Fig. 4D**). Antitoxin genes found in the NCBI BLAST pool likely contain *relBs* isolated from both soil and non-soil microbes; however, since this database does not contain isolation location information, this cannot be definitively determined. Among the functional RelE-neutralizing RelB variants identified from the NCBI BLAST database, most were from genera commonly associated with enteric Proteobacteria (except for one from Verrucomicrobiota), which may be unsurprising due to their close relation to *E. coli* (**Fig. S6**). Overall, these data suggest that if *E. coli relE* is introduced into a soil environment, many resident microbes could lack a protective anti-toxin and would thus be vulnerable to the toxic effects of *relE*.

### In silico campaign reveals relE to be a promising partner for gene overlaps

Finally, we explored the general feasibility of creating gene overlap pairs between *relE* and 96 other genes of interest, including conditionally essential or essential *E. coli* genes, using the CAMEOX pipeline^77^. In all cases, *relE* was the smaller gene and encoded within the +1 or +2 reading frame of the larger partner gene. A total of 94,673 unique overlapping sequences were generated (∼1,000 per gene pair). To compare overlap feasibility between genes, a Z-score was computed based on a Potts’ negative pseudologlikelihood (NPLL) of each sequence, which was normalized by the scores of natural sequences in the ortholog pool (**Fig. 5A** and **S9A**). For 35 gene-overlap pairs, we identified at least one plausibly functional solution (Z < 1 for both genes), and for five of those gene pairs, we identified at least one high confidence solution (Z < 0 for each gene) (**Fig. 5B**). Overall, 2.1% of the gene-overlap sequences were estimated to be at least plausibly functional (1,986 sequences of 94,673 total), underscoring the high computational cost of these efforts (**Fig. S9A**). Overlapping RelE sequences with estimated high-confidence functionality show conservation similar to that of naturally occurring RelE sequences (**Fig. 5A** and **S9B**), despite individual solutions having as little as 36% identity to WT RelE (57% ID to nearest ortholog). Predicted structures of high-confidence variants also display high structural similarity to WT RelE orthologs (RMSD 0.840) (**Fig. 5C**). These data suggest that other gene-overlaps generated with *relE* would likely produce functional toxin sequences and that *relE* could be a promising gene-overlap partner for further study in soil deployed organisms (e.g. *Bacillus* and *Pseudomonas*).

**Figure 5.**
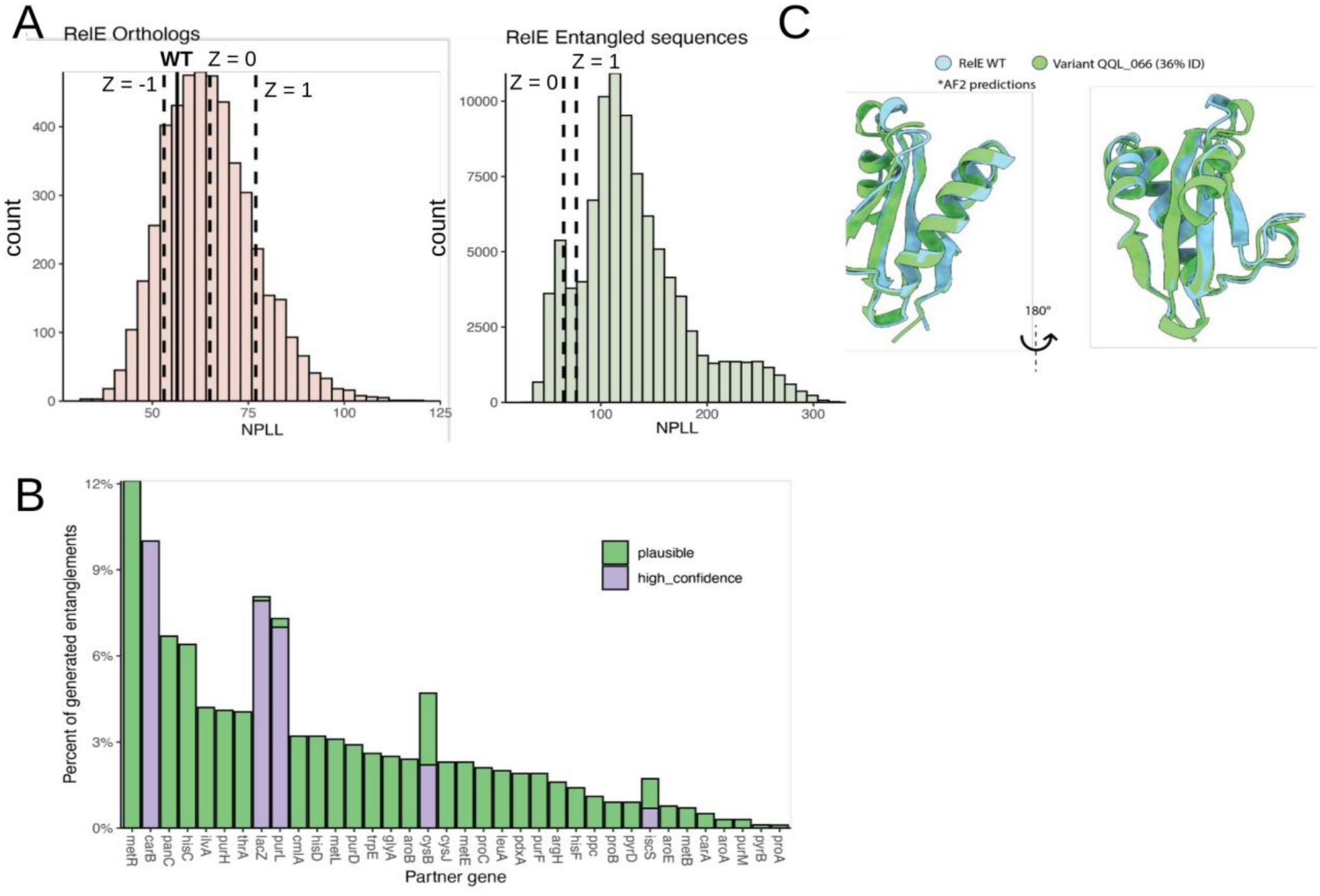
The *relE* gene is compatible for gene overlap with other conditionally essential and essential partner genes. **(A)** Histogram showing distribution of negative pseudologlikelihood (NPLL) scores of RelE orthologs and RelE variants generated by gene overlap. Z scores for each sequence were determined by calculating the Potts’ negative pseudologlikelihood (NPLL) and normalizing by the ortholog scores. WT *E. coli* RelE is shown as a black vertical line and dashed lines indicate cut offs for different Z scores. **(B)** Percentage of generated RelE entanglement solutions per partner gene. Plausible pairs (green) had a Z-score < 1 for both genes and high confidence gene pairs (purple) had a Z-score < 0 for both genes. **(C)** AlphaFold2 structural predictions comparing WT RelE (blue) to a 36% sequence identity variant (green).

## DISCUSSION

In this study, we evaluated the efficacy and failure modes of a toxin-based HGT restriction strategy across diverse, non-model microbial contexts. We show that a gene overlap strategy, whereby a toxin (*relE*) is encoded within a GOI (*ilvA*), restricts the transformation of the GOI across soil-derived bacterial hosts of increasing complexity, ranging from individual bacterial isolates to soil-extracted communities. Our results suggest that the toxin RelE is an effective and versatile overlap partner given its small size (<100 amino acids), broad functional efficacy (presumably due to its minimal mRNA cleavage specificity^58,78,79^), limited inactivation through natural immunity in soil environments, and ability to be encoded within many genes of interest *in silico* with plausible fitness scores. These data extend prior proof-of-concept studies^41–44^ and support gene overlap as a strategy for limiting dissemination of engineered DNA in environmental contexts. The findings here also provide important design considerations for evaluating other gene overlap pairs and HGT prevention strategies in the future.

One potential failure mode for toxin-based biocontainment is innate immunity in environmental microbes^67,70,73^. By screening nearly 2,000 *relB* antitoxins from a diverse range of bacteria, our study provides an evaluation of the natural resistance potential to the *E. coli* RelE toxin. Nearly all soil organisms in the Genomes Online Database either lacked a predicted RelB (2,238) or encoded a *relB* that failed to immunize against the toxic effects of RelE (373/377 tested) (**Fig. 4**). This highlights the benefit of using a toxin sequence derived from enteric bacteria for biocontainment in soil environments, where we speculate that there may be a lack of evolutionary pressure to maintain functional RelE antitoxins. Conversely, the use of this *relE* overlap design in human health applications is cautioned given the likelihood of encountering microbes that encode RelBs with >50% sequence identity to *E. coli* RelB, which was the functionality threshold indicated by our assay. Furthermore, human disturbed soils—where GEM deployment is potentially relevant—may be more likely to harbor RelE-resistant microbes^80,81^. Therefore, pairing an overlapped toxin to the appropriate environment devoid of its cognate antitoxin is an important design consideration for future biocontainment efforts. The risk of natural immunity may be further diminished by incorporating toxin gene*-*overlap designs that diverge from the WT amino acid sequence. For example, in a recent study, the vast majority of redesigned, overlapping *hicA* toxin variants were no longer inactivated by the cognate HicB antitoxin^42^. Also, multiple homologous toxin-antitoxin pairs within a given genome have been found to have no cross-reactivity even with >60% sequence identity to each other^82–84^. Therefore, attaining enough RelE sequence divergence to maintain broad toxicity while breaking antitoxin activity should be achievable with gene-overlap^85^.

We also confirmed the mutational escape mechanisms of toxin-containing gene overlap designs seen in previous work by sequencing plasmids of transformants from multiple species. The most common escape mutants were large deletions that spanned the promoter region and oftentimes the entire *ilvA/relE\** overlap, rendering both the toxin and the GOI non-functional. This is consistent with prior transformation results from two studies: one used a similar *ilvA*/*toxin* overlap design in *E. coli*, where escape mutants were inactivated for both *ccdB* and *ilvA*^41^; and the other from our previous work with this *ilvA/relE-*based kill-switch circuit where the majority of escapee events inactivated both genes^43^. However, we also observed decoupling mutations within the non-essential C-terminus of *IlvA* which eliminated toxin function while presumably preserving IlvA function. This vulnerability to toxin inactivating deletions which preserve GOI function may be abolished using a more strategic overlap design in a position essential for GOI function.

Our community-level experiments show that microbes in a consortium may behave differently than when individually tested. We observed that abundance and individual transconjugation rates are not always reliable indicators of species performance in a community setting. For example, *Variovorax sp.*, which experienced a high conjugation efficiency individually, was found in a comparatively low abundance in the 5-member SynCom transconjugants pool (**Fig. 2B-C**). In the soil-extracted community, we saw that even without the toxin (*ilvA^WT^*), only a subset of taxa acquired the vector (three of the 13 species), and the presence of *relE* further narrowed that recipient range (**Fig. 3C** and **S4**). These findings are consistent with prior reports that plasmids invade an unexpectedly narrow and unpredictable set of species in soil bacterial communities despite a broad host range *in vitro*^49,55^, and that the mere presence of additional community members can impact conjugation efficiency^86,87^. This underscores a key consideration for environmental deployment: transfer frequencies measured in isolation are not reliable predictors of behavior in complex communities, where growth rate, abundance, spatial structure, and interspecies interactions can all shape outcomes^47,48,88,89^. Although biocontainment testing in real-world environments would offer the most complete picture of these dynamics, it is rarely feasible at scale. Using synthetic or environment-derived microbial communities could provide insights into community dynamics and interactions without requiring exhaustive field deployment^89^. Furthermore, we suggest that utilizing the large-scale antitoxin screening approach introduced here (**Fig. 4**) could serve as a scalable alternative for anticipating these risks.

To evaluate gene overlap efficacy across a broad host range, we focused on using methodology that maximizes transformation efficiency and detection of transfer events including electroporation, direct conjugation, and high-copy plasmids. However, there are important limitations to this approach. For example, our use of an *E. coli* MFDpir donor, chosen to maximize transconjugation rates, may have inadvertently limited our recipient range^90–93^. Additionally, our FACS-based community conjugation assay required an outgrowth step after sorting, which likely reduced community complexity and may have biased the recovered transconjugant pool toward faster-growing or more readily recoverable taxa. More recently developed methods for tracking HGT events should be used in future efforts to more accurately evaluate HGT in microbial communities without impacting diversity^94^. For example, one study constructed a recombinase-based memory system to encode DNA-uptake events as stable, heritable changes in the genome^95^. Another study created a genetic reporter that detects DNA transfer events and produces a measurable volatile gas^96^. These methods eliminate the need for outgrowth for detection and allow for direct measurement of transient transfer events. Furthermore, our experiments were not conducted under conditions that selected for IlvA function, which could impact the frequency of transformation. For example, in a recent study, transformation tests using an overlap design composed of a toxin inserted out of frame within *tetA* (tetracycline efflux gene) revealed lower rates of transformation under conditions selecting for GOI function (i.e., in the presence of tetracycline), presumably because the most frequently occurring toxin inactivating mutations had a collateral effect on TetA function^44^. Similarly, despite *relE* being encoded within a nonessential region of *ilvA*, selection for IlvA function prolonged the kill switch stability by selecting against mutations that abrogate both functions^43^. HGT testing in more environment types, with more diverse donors (including commonly deployed chassis organisms), and with additional toxin-cargo pairs will be needed to establish further generalizability of gene overlap to mitigate HGT.

## MATERIALS AND METHODS

### Bacterial strains and culture conditions

*All bacterial species were grown in* Luria–Bertani (LB) or 1X Reasoner’s 2A (R2A) (Teknova, cat # R0005) media at either 30°C or 37°C and supplemented with antibiotic when appropriate. All strains were grown overnight either with shaking at ∼220 rpm or statically, unless otherwise noted. The list of strains used in this study is included in **Supplementary Table S1**.

### Construction of plasmids and mutant strains

Primers (**Table S2**) were ordered from Integrated DNA Technologies (IDT), and constructs were amplified by polymerase chain reaction (PCR) with Q5 High Fidelity polymerase (NEB). For all vectors, cloning was completed using InFusion (Takara Bio), according to the manufacturer’s instructions. All plasmids were sequence verified by Plasmidsaurus whole plasmid sequencing. All plasmids were cloned into Takara Stellar Competent *E. coli* using heat shock according to the manufacturer’s instructions and were maintained in LB medium with the appropriate antibiotic. See **Table S1** for a detailed list of all mutant strains and plasmids used throughout this study.

### Assessment of growth in liquid culture

*P. protegens* cells were grown overnight in LB medium with Kanamycin 20 µg/mL and 0.5 mM cumate, then washed twice in minimal medium. M9 minimal medium (Sigma) was supplemented with 1 mM MgSO_4_, 100 mM CaCl_2_ and 20 mM glucose and 0.001% (w/v) rhamnose as previously described^43^. Cells were then diluted 1:25 in M9 minimal medium with kanamycin in Nunc™ Edge™ 96-Well flat bottom microplates (ThermoFisher). Assays were performed at 30°C with linear shaking, and growth was kinetically monitored by measuring OD_600_ on an Agilent HTX plate reader.

### Transformation frequency assessment

Plasmids were transformed into different species using either electroporation, natural transformation or conjugation. All strains were grown overnight with aeration before performing transformation and the specifics for each species are stated below. For all species, after transformations were complete, serial dilutions were performed on LB or R2A agar with and without the appropriate antibiotic. Plates were incubated statically overnight for ∼24-48 hours before colonies were counted. Transformation frequency was calculated by dividing the number of transformant colony-forming units (cfu) by the total viable colonies. Negative control reactions where no DNA was added were also performed for each strain.

Vectors were transformed into *Pseudomonas* strains via electroporation as described previously ^43,97^. Briefly, all Pseudomonas strains were grown overnight in LB at 30°C with shaking, washed once in 300 mM sucrose via centrifugation at 17,000 g for 1 minute, then 10X concentrated by resuspension in sucrose. Cells were transformed with the *Pseudomonas* specific vector P_JUMP-T24_ via electroporation at 2.5 kV after adding 100 uL of 10X concentrate and ∼100 ng of plasmid DNA in a 2 mm cuvette. Cells were then incubated with 1 mL LB with shaking for 3 hours before plating on LB agar with kanamycin 20 µg/mL. Plates were incubated overnight at 30°C to determine colonies counts.

*Stenotrophomonas rhizophila* and *Pantoea vagans* were transformed via electroporation similarly to *Pseudomonas* strains but with key differences. Sterile water was used during the wash and resuspension, and cells were transformed with RSF1010 origin vectors. Outgrowth cultures were plated on LB agar with gentamicin 15 µg/mL.

For *Acinetobacter baylyi,* transformations were performed as previously described^98^, taking advantage of the constitutively active natural competence of *A. baylyi* ^98^. Briefly, strains were grown overnight in LB medium. Then, ∼10^8^ cells were diluted into 450uL fresh LB medium, and ∼50 ng of RSF1010 plasmid DNA was added. Reactions were incubated at 30°C with agitation for 5 hours and then plated on LB agar with and without gentamicin 5 µg/mL. Agar plates were incubated at 37°C statically to determine colonies counts.

For preparing electrocompetent *Rhodoccus opacus*, an overnight culture was used to inoculate LB supplemented with 0.85% glycine and 1% sucrose at a 1:20 dilution and grown at 30°C with shaking until an OD_600_ of 0.5 was reached. Cells were washed twice with cold sterile water via centrifugation at 5000 g for 10 min, concentrated 20-fold and then frozen at -80°C. For transformation, 100 uL of cells were thawed on ice and ∼100ng of pDD56 plasmid was added. Cells were heat shocked at 45°C for 5 minutes, placed on ice for 1 minute and then electroporated at 2.5 kV in a 2mm cuvette. Cells were then incubated with 1 mL LB with shaking for 3 hours before plating on LB agar with and without kanamycin 100 µg/mL. Plates were incubated overnight at 30°C before counting colonies.

For preparing naturally competent *Bacillus subtilis* 168 (ATCC #23857), cells were grown overnight in *Bacillus* minimal media (1X minimal salts (15.1 mM (NH₄)₂SO₄, 85 mM K₂HPO₄, 39.6 mM KH₂PO₄, 6.46 mM Trisodium citrate, 0.812 mM MgSO₄·7H₂O), 0.5% (w/v) glucose, 0.1% (w/v) casamino acids) and then subcultured at a 1:2 dilution in minimal media for 3 hours at 37°C with shaking. Fresh starvation medium (1X minimal salts, 0.5% (w/v) glucose) was added at 1.6X the original volume and grown for another 2 hours. Glycerol was added to 10% w/v and cells were flash frozen on dry ice^99^. To prepare DNA, pDR111 vectors^57,100^ (which inserts at the amylase gene *amyE)* were linearized via digestion with enzymes XhoI and SpeI (NEB) following manufacturer’s instructions and then concentrated using column purification (Zymo DNA Clean and Concentrate). For transformation, ∼500 ng of DNA was added to 250 uL of competent cells thawed on ice and then incubated at 37°C with shaking. After 30 minutes, 500 uL of SOC was added and cells were incubated with shaking for 1 more hour before dilution plating on LB agar supplemented with and without spectinomycin 100 µg/mL and 0.5% xylose. Plates were incubated overnight at 37°C before counting colonies.

### Synthetic soil community

Strains were procured from the Zengler Lab and protocols were generally followed as previously described^59^. To determine which of the 16 soil community members to use in the transformation assay, we probed each member individually for resistance to tetracycline (10 µg/mL) and plasmid compatibility with the RSF1010 vector. We then downselected to 5 members (*Rhizobium* sp., *Bosea* sp., *Lysobacter* sp., *Variovorax* sp. and *Burkholderia* sp.) for further studies. Strains were individually grown in R2A and grown with shaking at 30°C for 48 hours. To produce the mixed community, 10^5^ cfu per isolate was inoculated together in 5 mL R2A and grown with shaking at 30°C for 48 hours (assuming OD_600_ of 1.0 is equivalent to 10^9^ cells/mL). Transformation frequency was assessed via conjugation with donor *E. coli* MFDpir strains harboring the appropriate RSF1010 plasmid. For mating, the donor strain was grown overnight at 37°C in LB supplemented with 0.3 mM DAP and tetracycline (10 µg/mL). All cultures were washed once with 0.5% NaCl via centrifugation at 17,000 g for 1 min and then 10^8^ cells of both the recipient and donor were mixed together and spotted on a dry R2A agar +0.3mM DAP plate. After incubation for ∼5 hours at 30°C, the spots were scraped up, resuspend in 1 mL R2A and plated on R2A agar with and without tetracycline 10 µg/mL. Plates were then incubated statically at 30°C for 48 hours.

### FACS HGT assay

Soil samples were gathered from the University of California Hopland Research and Extension Center (Hopland) field station in southwestern Mendocino County, CA, United States (39° 00′ 14.6″ N, 123° 05′ 09.1″ W)^61^. Soil culture was prepared by suspending 5g of Hopland bulk soil in 50 mL of PBS supplemented with cycloheximide and vortexing on high speed for 5 minutes. Then, 1 mL of soil suspension was grown for 48 hours in 50 mL R2A at 30°C with shaking. For mating, the donor *E.coli* S17 strain (Δ*dapA*::*mCherry*)^62^ was grown overnight at 37°C in LB supplemented with 0.3 mM DAP and gentamicin (15 µg/mL). All cultures were washed once with 0.5% NaCl via centrifugation at 17,000 g for 1 min and then 10^8^ cells of both the recipient and donor were mixed together and spotted on a dry R2A agar +0.3 mM DAP plate. After incubation overnight at 30°C, the spots were scraped up, resuspended in 1 mL R2A, and assessed for transformants using Fluorescence based Cell Sorting (FACS) on a Sony SH800 Cell Sorter. Cultures were diluted to 10^7^ cfu/mL and 3 million events were sorted into two bins, soil only (dark) and transconjugants (green only). Sorted cultures were inoculated in 10 mL R2A media and grown overnight with aeration in preparation for 16S rRNA sequencing. The donor population was determined by events counted in the red only bin. Background was calculated by determining the number of events in the green bin when each donor strain was sorted alone and multiplying that by the donor population events in the mating population. Transformation frequency was determined by subtracting the background noise from the number of transconjugant events (green only) and then dividing by the number of soil population (dark) events. Gates were determined by flowing green only, red only, green and red, and “dark” cell populations through FACS and drawing bins around distinct populations of cells by eye (**Fig. S3**). A fluorescence compensation matrix was determined from the dark, green only and red only conditions. Using the Sony SH800 FACS software, the compensation matrix and gates were applied to all conditions and replicates before sorting or determining event counts from each gate.

### Whole genome and 16S rRNA sequencing

Library preparation and sequencing was performed by SeqCenter. For whole genome sequencing, single colonies of each strain were grown to saturation in LB or R2A medium. For 16S rRNA gene sequencing, saturated cultures after the final steps in the Hopland soil-extracted community FACS and SynCom mating experiments were used. Pellets were prepared by centrifuging 10^9^ cells at 16,000 x *g* for 1 min, removing supernatant and freezing at -80°C. These frozen pellets were shipped overnight to SeqCenter, where DNA extraction was performed (Zymo DNA Miniprep CAT# D3024). For whole genome sequencing, libraries were created with an Illumina DNA Prep kit and sequenced on an Illumina NovaSeq 6000 with 2 × 151 bp paired-end reads. Whole genome assemblies were provided by SeqCenter. To determine the sequence identity of RelB in each strain, Qiagen CLC Workbench BLAST software was used to search the WT *E. coli* RelB amino acid sequence against the proteome of each genome. For 16s rRNA sequencing, samples were prepared using Zymo Quick-16S kit with phased primers targeting the V3/V4 regions of the 16S rRNA gene (F primer CCTACGGGDGGCWGCAGCCTAYGGGGYGCWGCAG, reverse primer GACTACHVGGGTATCTAATCC). Following clean-up and normalization, samples were sequenced with over 100 k reads on an Illumina NextSeq 2000 System with 2 × 301 bp paired-end reads.

For 16S rRNA sequencing analysis, amplicon sequence variants (ASVs) were constructed from the demultiplexed fastq files by first removing adapter sequences with cutadapt v4.6 and further filtering for quality and overall length using DADA2 v1.32.0 (parameters trimLeft = c(0, 0), truncLen = c(260, 230), maxN = 0, maxEE = c(2, 2), truncQ = 2, rm.phix = TRUE). Sequence errors were learned using a modified LOESS function inside DADA2, and *de novo* chimera detection was done using removeBimeraDenovo() with the “consensus” method. A phylogenetic tree was constructed with fasttree v2.1.11 after aligning ASVs with mafft v7.505. ASV taxonomy was assigned with RDP training set 18.

### RelB variant library screen

The JGI Genomes Online Database (GOLD)^69^ was used to find 4,157 bacterial genomes (525 isolate genomes and 3,602 metagenome assembled genomes (MAGs) with “soil” as the environmental isolation location). The search for anti-toxin/toxin pairs homologous to *E. coli* RelB and RelE was completed using Tasmania^101^ and KEGG Hidden Markov Models (K18918 and K06218) against these MAGs. A list of RelB amino acid sequences from these organisms were downselected if they met the score cut-off of >10 for Tasmania or a score >0.5 for KEGG. Of the 1,919 metagenomes in which a RelB was identified, 3,945 RelB sequences were found, of which 2,476 were unique amino acid sequences. An additional 4,012 RelB sequences were collected from the NCBI Protein Database using the standard non redundant protein seq database and the PSI-BLAST algorithm. Default parameters were used except for setting the max target sequence to 20,000 and excluding *E. coli* from the searched organisms. These sequences were further shortlisted to 506 “soil MAGs” and 1,427 “other organisms from BLAST” RelB variants, based on their amino acid length (75-82 amino acids) for ease of downstream cloning.

An oligo pool containing 1,943 *relB* variant sequences with homology adapters aligning to the pJUMP-P*_rham_* plasmid was ordered from TWIST Biosciences. The oligo pool was amplified using TWIST recommended HiFi Kappa Hotstart protocol. Briefly, 14 cycles of PCR were used, and linear DNA was purified using Zymo DNA Clean and Concentrate kit. All steps after this were completed in triplicate. The resulting linear DNA was combined with 2:1 molar ratio of linearized pJUMP-P*_rham_* plasmid in an InFusion reaction. After incubating at 50°C for 15 min, the resulting assembly was transformed into Takara Stellar competent tubes via the commercial heat shock protocol. Enough transformations were completed to reach ∼50-fold library coverage (i.e.10^5^ transformants). Transformations were incubated on ice for 2 min and then outgrown for 1 hour with 1 mL SOC. The outgrowth was diluted 1:100 in LB with Kanamycin (50 µg/mL) and grown overnight with shaking at 37C. For each replicate, plasmids were isolated from each library via miniprep (Qiagen) and transformed via electroporation into *P. protegens* with chromosomally integrated P*_BAD_*_-*ribo*_-*relE*. Transformations were completed until the number of transformants in the non-selective condition resulted in at least 20-fold library coverage. After outgrowth at 30°C for 1 hour with 1 mL LB, each replicate was split into two and diluted 1:100 in the following: non-selective media (LB + Kan 20) or selective media (LB with Kan 20, 0.1% arabinose, 1.0 mM Theophylline, 0.001% rhamnose). These cultures were grown overnight shaking at 30°C and plasmid libraries were isolated via minipreps. Illumina library preparation and paired end 2x150 bp sequencing was completed on the plasmid library pools by CD Genomics. Libraries were sequenced on an Illumina NextSeq with 1 million reads per sample. Sequencing data was processed with quality and adapter trimming using trim-galore (https://github.com/FelixKrueger/TrimGalore) with default parameters. Sequences with read counts in the non-selective condition above five were downselected for further analysis (1,445 sequences). Relative enrichment was calculated by determining the relative frequency of each RelB variant in the selective condition (with inducers), normalized to the non-selective control condition with no *relE* induction and values above -0.3 were considered functional. RelB sequences and metadata are found in **Table S3**.

### Phylogenetic tree

To construct the phylogenetic tree of the genomes containing *relB* sequences shown in **Figure 4**, we used the conserved ribosomal protein S3 gene (*rpS3*) as a single-copy marker^102^. The 506 *relB* sequences from the GOLD isolate/MAG genomes came from 375 unique genomes (some genomes had multiple unique *relB* sequences). These genomes were searched for the rps3 gene sequence using the KEGG K02982 HMM. In total, 348 of 375 MAG/isolate genomes had a rps3 sequence identified (all as a single copy), and these genomes contained 470 of the 506 *relB* sequences. For the 1,427 *relB* sequences identified from the BLAST strategy, most (1,084) of these were from the non-redundant database that are found in one or more genomes. A custom python script was used to get all NCBI taxonomy IDs (taxids) corresponding to the protein accessions, and genome protein sequences were obtained from all refseq “representative” genomes from those taxids. The protein sequences from these representative genomes were similarly searched for K02982 resulting in 133 Blast genomes with an rps3 sequence. The 481 rps3 sequences were filtered to remove sequences that were less than 200 amino acids in length. The final 472 sequences were aligned with Muscle v5.3 and non-informative positions were removed with trimAl v1.5.rev0 (using -strictplus) and a tree was made with fasttree v2.1.11. Due to the non-redundant nature of the BLAST genes, the node tips on this tree are not always monophyletic.

### CAMEOX entanglement campaign

We used CAMEOX as recommended^41,77^ with slight modification to the MSA building workflow. Briefly, we used *phmmer* to search the Uniref90 database with the *E. coli* wild-type RelE amino acid sequence and retained match sequences at least 70% of the length of the wild-type and less than 90% amino acid identity, resulting in 4766 high-confidence sequence orthologs. We used the MSA of these orthologs to generate a sequence HMM and Potts’ model of RelE, and these models were the inputs to the CAMEOX entanglement algorithm. For each overlapping partner gene, a similar procedure was followed and used as corresponding input. We aimed to generate a total of 1,000 diverse entanglements for each pair using several CAMEOX control flags: (1) overlap in either the +1 and +2 frames, (2) “random” and “equal” weighting of each partner conservation, and (3) with or without greedy optimization using the Potts’ model scoring. Ultimately, we generated 94,673 unique entangled sequences containing RelE and another partner gene. To score these entangled sequences, we Z-normalized the negative pseudo-loglikelihood default CAMEOX score using the mean and standard deviation of scores for orthologous proteins in the MSA.

### Statistics

Statistical differences were assessed by Student’s t-test using GraphPad Prism software v. 10.0.0. Statistics were performed on log-transformed data.

## DATA AVAILABILITY

All relevant data are either within the manuscript or supplemental information files.

## ACKNOWLEDGEMENTS

We thank the Harris Wang lab for sharing the donor *Escherichia coli* strain, the Ankur Dalia Lab for sharing the *Acinetobacter baylyi* ADP1 strain, and the Karsten Zengler Lab for sharing the synthetic microbial community. We thank Christina Kang-Yun for assistance with whole-genome sequencing data analysis, Bentley Lim and Dante P. Ricci for helpful discussions and instrument training for FACS, and the Jennifer Pett-Ridge lab for providing the Hopland, CA soil samples. We also thank the IMAGINE Biosecurity team at NLR for helpful discussions. Funding was provided by the U.S. Department of Energy, Office of Science, Office of Biological and Environmental Research, Secure Biosystems Design Program, Lawrence Livermore National Laboratory’s BioSecure Scientific Focus Area #SCW1710. This work was carried out under the auspices of the U.S. Department of Energy by Lawrence Livermore National Laboratory under Contract DE-AC52-07NA27344 (LLNL-JRNL-2027868).

