## Supplemental Information for "Gene-overlap with RelE toxin limits horizontal gene transfer in microbial soil derived communities"

[1]Biosciences and Biotechnology Division, Lawrence Livermore National Laboratory, Livermore, CA 94550
*Correspondence to: park36@llnl.gov


**This document includes:**

Figs. S1-S9

Tables S1-S3

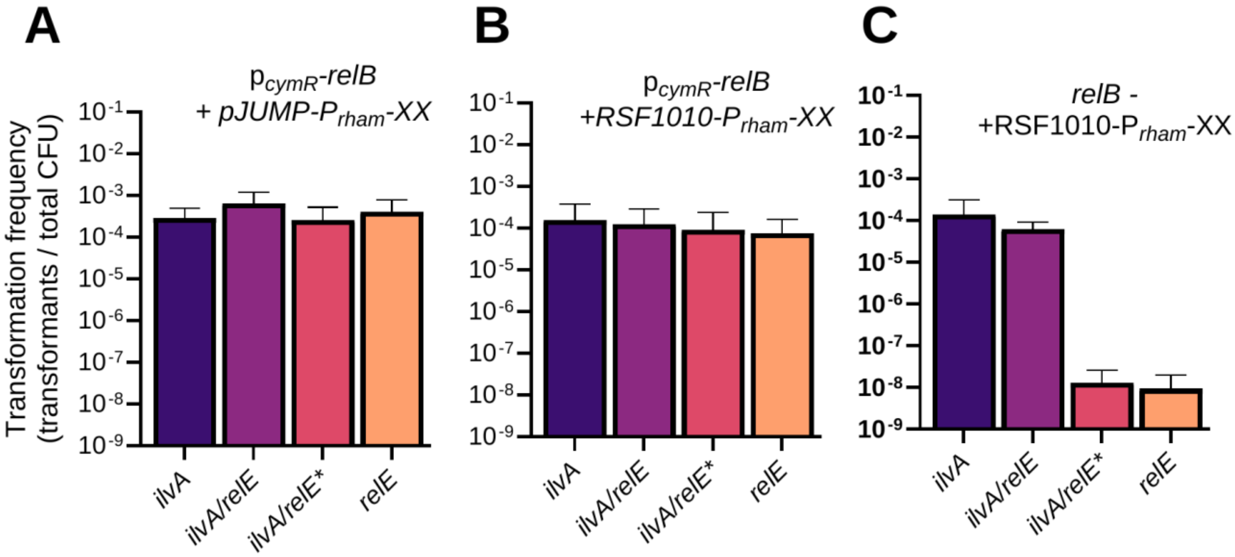


**Fig S1. *ilvA*/*relE** prevents transformation of an engineered vector into *P. protegens*.** The strain *P. protegens* Δ*ilvA*Δ*tdcB* $P_{cymR}$-*relB* was transformed with the indicated vectors and plated on LB+agar with 0.5 mM cumate and the appropriate antibiotic to select for transformants with antitoxin induced: **(A)** pJUMP-T24 vectors and (**B**) RSF1010 vectors harboring either *ilvA*, *ilvA*/*relE*, *ilvA*/*relE** or *relE*. (**C**) WT Pf5 (*relB-*) was transformed with the same RSF1010 vectors and plated on LB+agar with the appropriate antibiotic to select for transformants. Transformation frequency is calculated as the fraction of cells that were transformed in each reaction (i.e. the number of transformants / total viable counts). All data are shown as the mean ± standard deviation (SD) and are from at least three independent replicates.

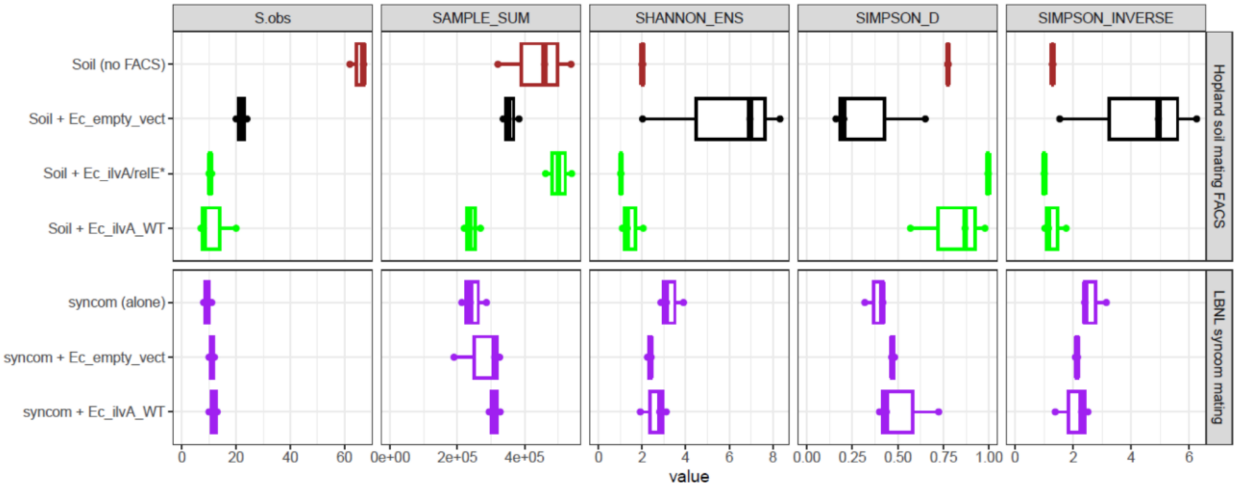


**Fig S2. Alpha diversity metrics on 16S rRNA sequencing data**. Box plots compare 16s sequencing data from the soil mating FACS and synthetic community (syncom) experiments using various indices. Diversity metrics include the observed richness (S. obs), total number of sequencing reads per sample (sample_sum), Simpson D, Simpson D inverse and Shannon index. Brown, soil-extracted samples after overnight growth in R2A before mating or FACS. Black, FACS sorted dark gate (non transconjugant) population of soil samples after mating with MFDpir donor**.** Green, FACS sorted green gate (transconjugant) population after mating. Purple, synthetic community experiments. Box plots represent the median and the upper and lower quartile, while the whiskers demarcate the range.

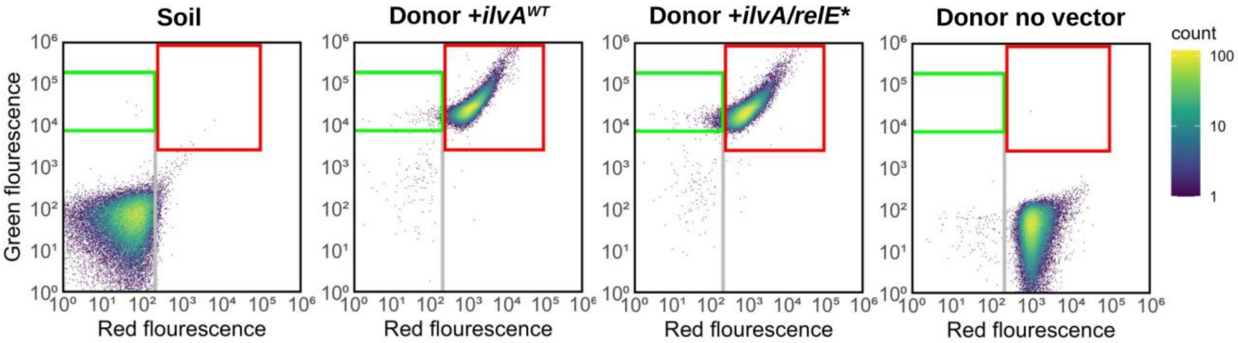


**Fig S3. Control populations used in the FACS experiments to determine gating.** The soil only population was mostly captured in the low green fluorescence, low red fluorescence “dark” gate (grey box). The *E. coli* donors harboring the RSF1010 vectors with either $ilvA^{WT}$ or *ilvA/relE** were observed mainly in the high red fluorescence, high green fluorescence gate (red box). The *E. coli* MFDpir donor with no vector appeared mostly in the low green fluorescence, high red fluorescence channels (red box). The *E. coli* donors overlap very little with the low fluorescence “dark” soil only gate (grey box). At least 100,000 events were sorted per condition. Each panel is representative of three independent replicates.

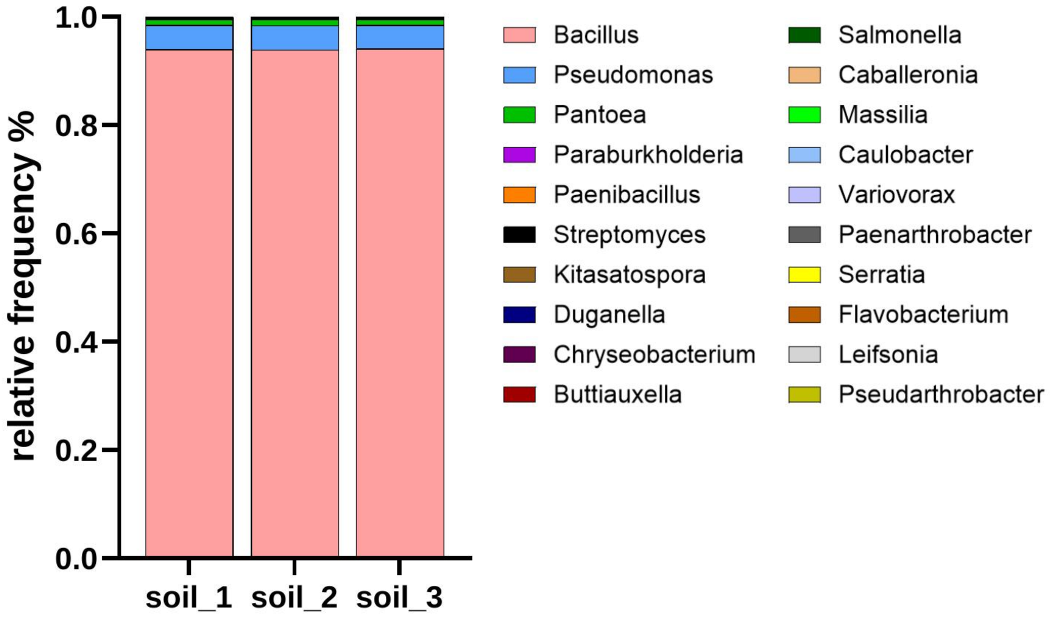


**Fig S4. Relative abundance of different taxa identified in the microbial community extracted from Hopland, CA grasslands soil.** We observed 20 distinct genera from 11 different phyla across three replicates. 16s rRNA sequencing was performed on the isolated soil community before mating and FACS sorting. Relative frequency was determined by dividing the read counts of each individual species by the total read counts for all species identified in that sample. Each bar represents one independent replicate.

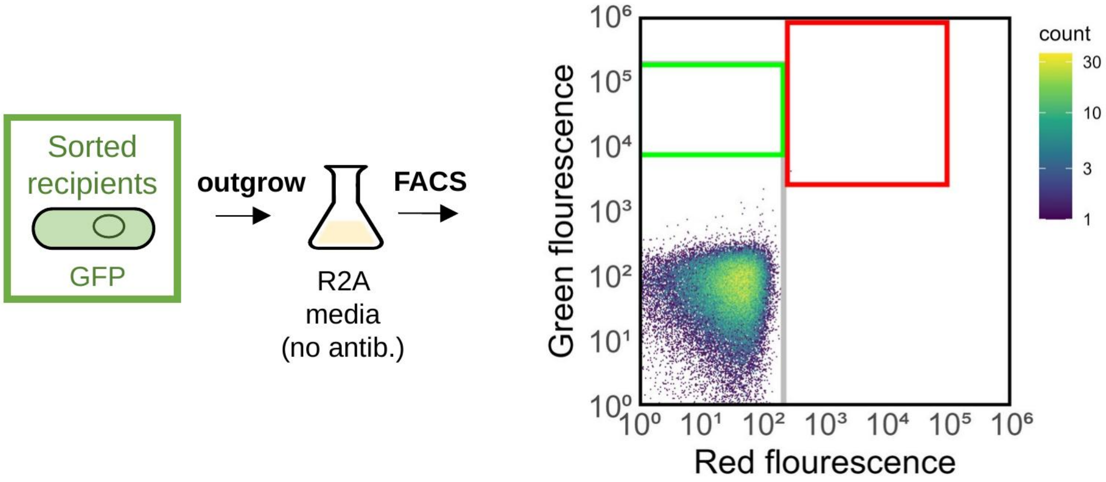



**Fig S5. Assessment of plasmid maintenance in soil microbe transconjugant recipients.** *E. coli* MFDpir donor harboring *gfp*-trackable RSF1010-*ilvA* plasmid was mated with a microbial community isolated from Hopland Soil and sorted for green gate transconjugants via FACS. After passaging overnight in R2A media without antibiotic selection, the culture was analyzed for fluorescence via FACS, where almost no events were observed in the green gate. This shows soil transconjugants do not maintain plasmid in the absence of selective pressure. This graph shows 100k events and is representative of three independent biological replicates.

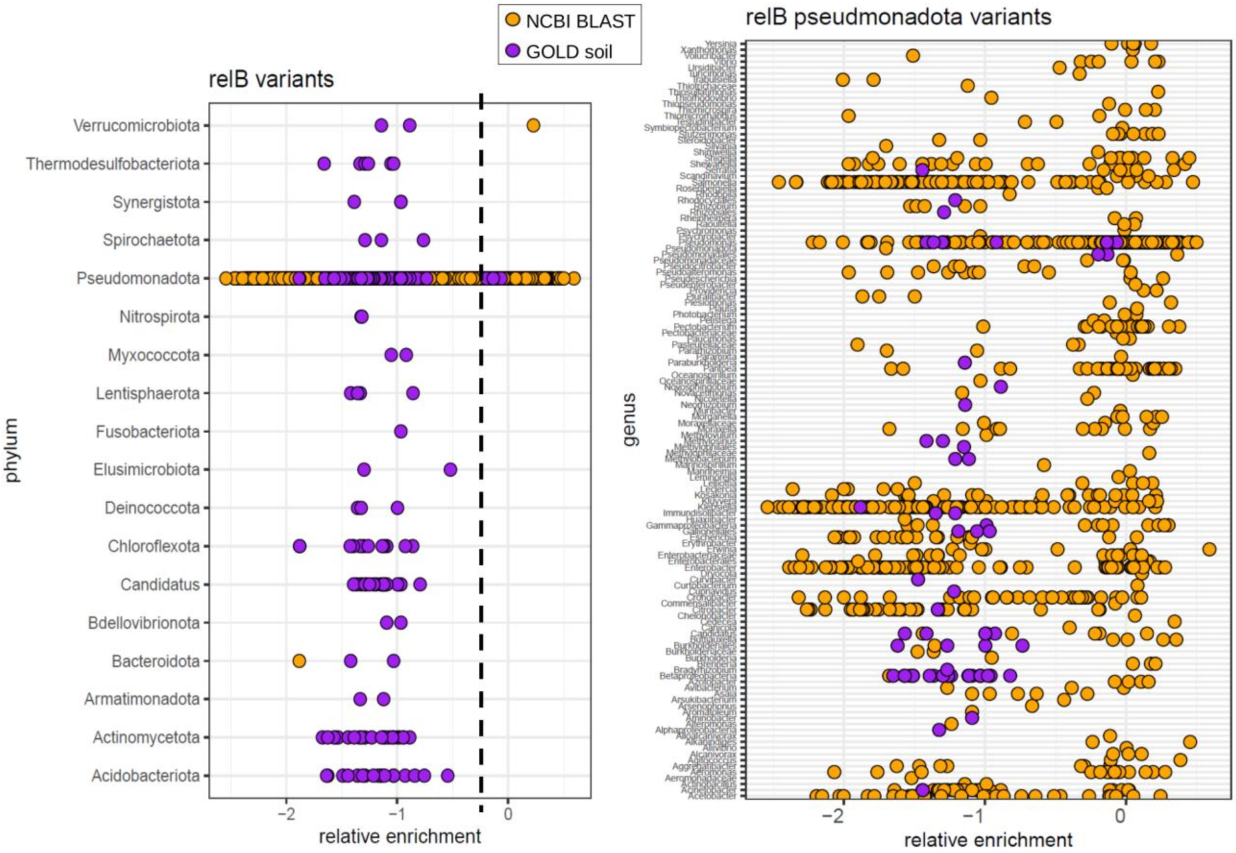


**Fig S6. Phylogenetic diversity of *relB* variant genes assessed in large-scale selection.** Dot plot shows the taxonomy (either phylum or genus) of each RelB variant tested in Fig. 4 versus the relative enrichment (functionality) of each variant. We observed 18 distinct phyla encompassing 163 distinct genera across the 1,445 variants examined. Orange, RelB variants identified with NCBI BLAST search. Purple, RelB variants identified as from soil microbes in JGI GOLD search. Vertical dash line indicates relative enrichment functionality cut off at -0.3. See **Table S3** for more details.

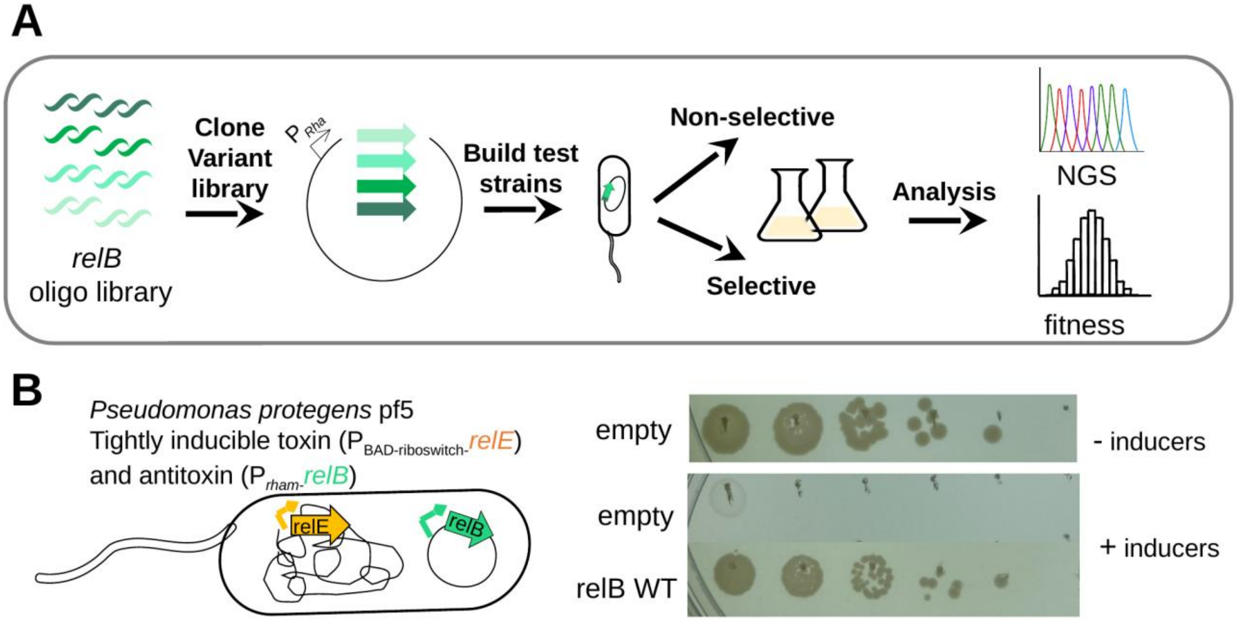



**Fig S7. Selection protocol to assess function of *relB* variants. (A)** Diagram showing an overview of the cloning protocol used for the *relB* oligo library seen in Figure 4. **(B)** Diagram of the genetic circuit components used in this study. *P. protegens Pf-5* harbors two expression constructs: a plasmid-based pJUMP-T24 rhamnose inducible antitoxin ($P_{rham\text{-}}$*relB*) and a tightly-controlled chromosomally-integrated theophylline and arabinose inducible toxin expression construct ($P_{BAD\text{-}riboswitch\text{-}}$*relE*). The right panel shows the *P. protegens* strain under selective (+inducers) and non-selective conditions (-inducers). A 10-fold dilution series of dense culture was plated on LB agar plates with or without inducers.

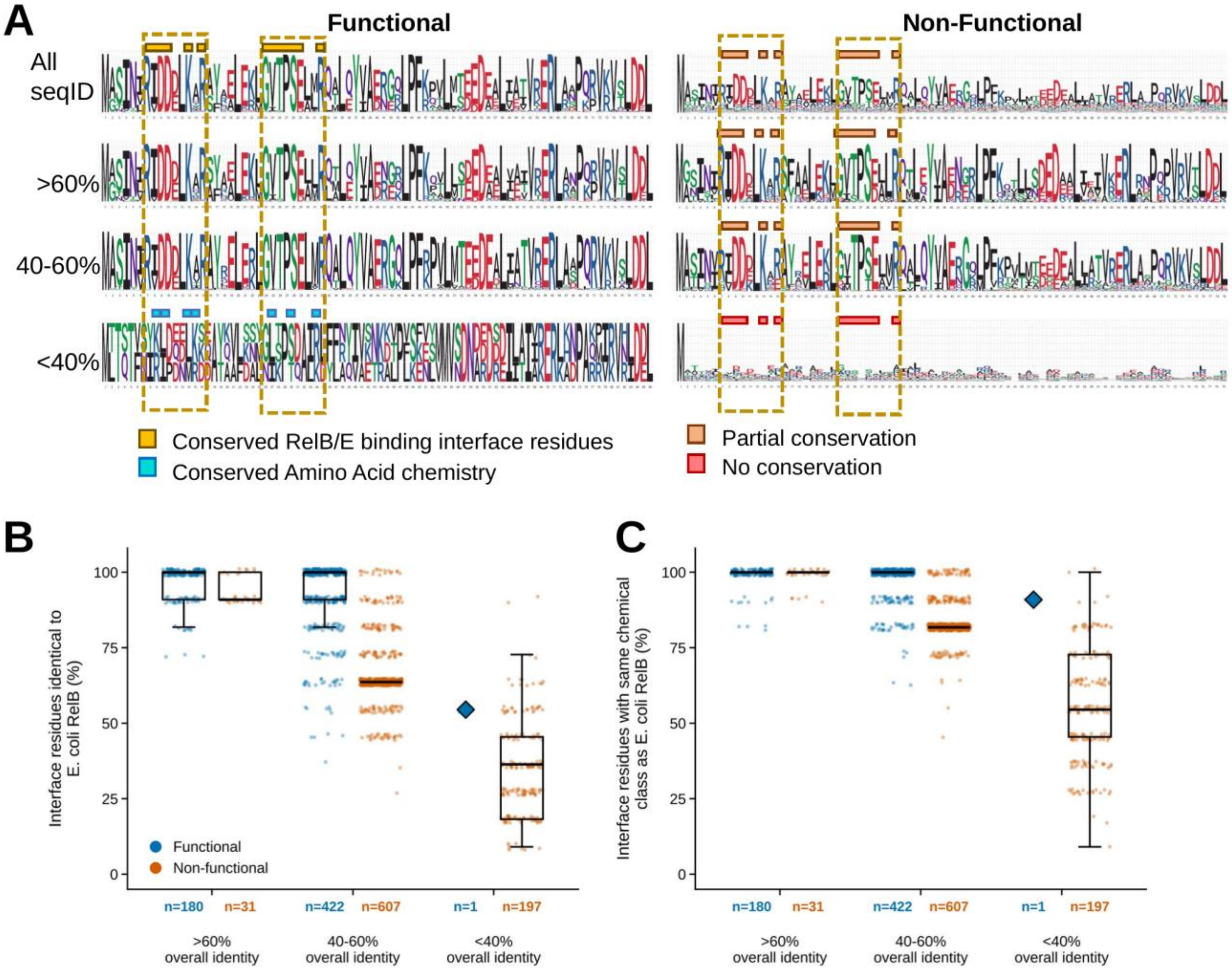



**D**

| Overall identity category | Function | n variants |
| --- | --- | --- |
| >60% | **Functional** | 180 |
| >60% | **Non-functional** | 31 |
| 40-60% | **Functional** | 422 |
| 40-60% | **Non-functional** | 607 |
| <40% | **Functional** | 1 |
| <40% | **Non-functional** | 197 |

**Fig S8. Sequence Logo of screened RelB variants, highlighting the conservation of RelB-RelE binding interface residues.** **(A)** Variants tested in Fig 4 were split into three categories for comparison, high (>60%), medium (40-60%) and low (<40%) sequence identity compared to *E. coli* WT RelB. Dashed lines indicate conserved regions of binding between RelB-RelE. Horizontal bars above amino acids indicate the conservation level at each of the important residue positions: full conservation (yellow), conserved amino acid chemistry (cyan), partial conservation (orange), no conservation (red). Conserved RelB-RelE interface residues from WT *E. coli* RelB are R7, I8, D9, D10, K13, R15, G24, V25, T26, P27 and R32. **(B, C)** Interface residue identity and chemical similarity compared between functional (blue) and non-functional (orange) RelB variants of the three different categories. Each variant was globally aligned to WT *E. coli* RelB (BLOSUM62) to map interface positions between variants. **(D)** Number of variants for each category of RelB that was used to make the sequence logo in A.

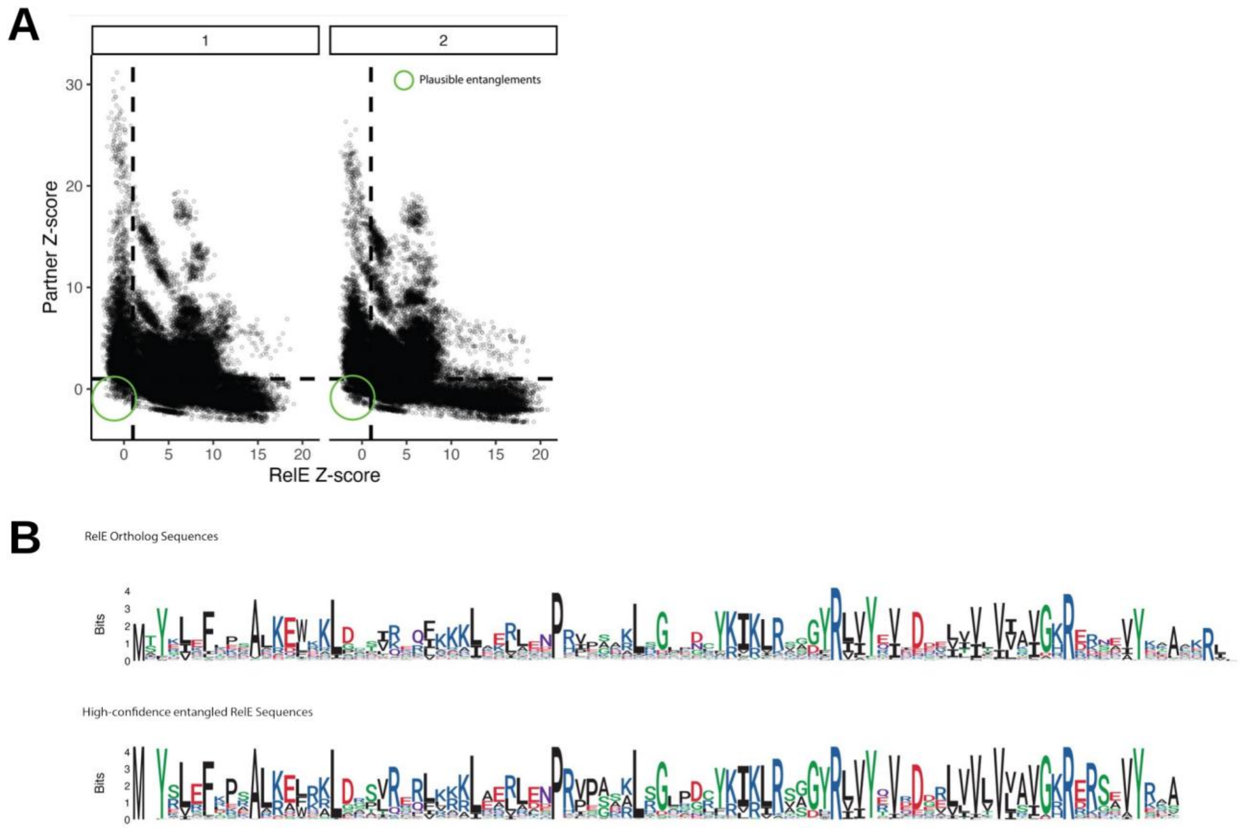


**Fig S9. RelE entanglement solutions with larger partner genes in frame 1 and frame 2. (A)** Scatter plots showing candidate entangled sequences generated in coding frame 1 and frame 2 and their predicted functional Z-scores. The dashed lines indicate the plausibility thresholds, and the green circles highlight plausible entanglements ($Z < 1$). **(B)** Sequence logos comparing natural RelE ortholog amino acid sequences with high-confidence entangled RelE sequences. The entangled sequences retain residue conservation at key positions while showing variation consistent with alternative overlap designs.

**Table S1. Strains used in this study**

see excel sheet called “supplemental tables”

[†] Strain numbers refer to an internal strain tracking system at LLNL. Strain requests will be granted upon request of the authors.

**Table S2. Primers used in this study**

see excel sheet called “supplemental tables”

**Table S3. RelB variant screen metadata**

see excel sheet called “supplemental tables”
